# Behavioral and Physiologic Testing to Assess Xylazine Impairment in Mice

**DOI:** 10.64898/2026.12.18.775352

**Authors:** Catherine M. Kerr, A. Nicolle Guillen, Erik Naylor, Taylor M. Richmond, Joselyn M. Pickett, Elena A. Edholm, Ginger K. Mueller, Vivian M. Hill, Dwight O. Deay, Peter A. Petillo

## Abstract

Xylazine is a veterinary α2-adrenergic agonist that has been increasingly detected in the illicit opioid supply. It is associated with prolonged sedation, impaired motor function, cardiovascular and respiratory depression, and severe soft-tissue injury. Despite its growing contribution in the polysubstance drug supply, the dose-dependent behavioral and physiological effects of xylazine remain incompletely characterized in laboratory animal models. To address this gap, we used behavioral and physiological assays commonly used in neurological disease models to systematically assess xylazine-induced impairment. We selected a battery of tests designed to measure motor coordination and balance (Rotarod and pole tests), sensorimotor function (adhesive-removal test), spontaneous activity (infrared activity monitoring), and vital signs (heart rate, respiratory rate, and blood oxygenation). Xylazine produced dose-dependent impairment across most behavioral and physiological endpoints. Motor coordination, balance, sensorimotor function, and spontaneous activity progressively declined with an increase in dose, with animals receiving 12 mg/kg exhibiting the most pronounced and persistent impairment. Xylazine also produced rapid reductions in heart rate, respiratory rate, and peripheral, but not arterial, oxygen saturation. Xylazine administration was also found to have an antinociception effect. This study establishes a dose-dependent profile of xylazine-induced neurological and cardiorespiratory impairment in mice. Additionally, it identifies behavioral and physiological endpoints that can be used to evaluate xylazine toxicity and potential interventions in preclinical studies.

## Introduction

Xylazine is a non-opioid α2-adrenergic agonist used in veterinary medicine to produce sedation, muscle relaxation, and analgesia. Although not approved for human use due to its potent depressant effects on the central nervous and cardiovascular systems, xylazine has increasingly been identified as an adulterant in the illicit drug supply, particularly in combination with synthetic opioids such as fentanyl [1-4]. This emerging pattern of polysubstance exposure has raised substantial public-health concern as xylazine continues to be self-administered within the drug using population.

In recent years, surveillance data from multiple regions in the United States have documented a rapid rise in xylazine detection in both seized drug samples and overdose fatalities [1, 3]. Studies examining toxicology reports have shown dramatic increases in xylazine-involved deaths, with some jurisdictions reporting prevalence rates exceeding 25% of opioid-related overdose deaths by 2020 [1, 5]. It is believed that the addition of xylazine to illicit opioids is to enhance or prolong sedative effects and to increase the duration of fentanyl, which may have contributed to its widespread use in the unregulated drug market [2, 5]. The use of xylazine can lead to sedation, bradycardia, hypotension, and respiratory depression [4, 6]. Importantly, the effects of xylazine are not reversable by naloxone. [7-10]. As a result of this, individuals experiencing overdoses involving both fentanyl and xylazine may exhibit incomplete clinical response to naloxone administration, which complicates emergency care and increases the risk of mortality [6, 8].

Despite the increasing relevance of xylazine to human drug exposure, the physiological effects of xylazine in small animal systems remain incompletely characterized, largely due to its historical role as a veterinary sedative rather than a primary subject of mechanistic research. As an α-2 adrenergic receptor agonist, xylazine produces dose-dependent sedation, analgesia, and cardiovascular depression, yet standardized physiological tests are limited [4]. Additionally, xylazine is rapidly metabolized and cleared, which can complicate pharmacokinetic and toxicological assessments thus limiting the sensitivity of conventional physiological assays [11]. These constraints have resulted in a relative paucity of validated small animal-based physiological tests specifically designed to isolate xylazine’s systemic effects.

To address this gap, we have leveraged previously established behavioral assays commonly used in neurological disease models, including Parkinson’s disease (PD), seizure, and stroke mouse models, to assess the physiological effect of xylazine [12]. Rotarod and pole tests, for example, are widely used to assess coordination and balance, while adhesive-removal paradigms measure sensorimotor responsiveness and fine motor performance [12-16]. Similarly, activity monitoring can quantify changes in spontaneous movement, and noninvasive physiological monitoring systems can measure changes in heart rate, respiratory rate, and oxygenation. These approaches do not imply that xylazine reproduces the neuropathology of PD, stroke, or seizure disorders; rather, they provide validated functional assays that can be adapted to pharmacologically induced impairment. The present study therefore applied these established behavioral and physiological tests to characterize the dose-dependent effects of xylazine in mice, with the goal of identifying sensitive endpoints for evaluating neurological, cardiorespiratory, and nociceptive impairment.

## Materials and Methods

### Animals and drug administration

Female BALB/c mice (8-20 weeks) (Jackson labs, Barr Harbor, ME) were used for behavioral and physiological testing. These studies were not originally designed to evaluate sex-dependent differences and therefore, only female mice were used to maintain consistency with previously collected study data and facilitate direct comparisons with historical experiments. All animals were group housed and maintained under a 12:12 LD cycle with food and water available *ad lib*. Unless otherwise indicated, experiments were conducted using groups of five mice. Xylazine was administered IP at doses appropriate to each experimental paradigm as described below. Atipamezole and Naloxone were administered IP at 2.5 mg/kg and 0.2 mg/kg respectively. Animals run with only saline injections (no xylazine) are indicated as Saline Control. All animal procedures were previously approved by the University of Kansas Institutional Animal Care and Use Committee (IACUC) (Protocol number 215-18).

### Motor Coordination

*Rotarod:* A five-lane Rota-Rod (ENV-547M; MED Associates) was used to assess motor coordination. Prior to formal testing, mice completed 3–5 practice runs on the Rota-Rod as training on the day of testing. For each trial, mice were placed on the rotating rod facing the back of the instrument with acrylic dividers to separate the lanes. Speed of rotation was progressively increased during the trials, starting at 4 rpm then gradually increasing to the maximum speed of 50 rpm. Latency to fall and rotation speed at the time of failure were recorded automatically for each animal, the maximum trial duration was 150 seconds. Baseline performance was recorded for all five mice. Following drug administration, mice were tested at 20 minutes and subsequently at 10-minute intervals until the 60-minute time point. Xylazine doses of 3, 6, and 12 mg/kg were evaluated.

#### Pole test

A vertical pole was used to assess motor coordination. The pole was 50 cm in height and 8 mm in diameter. It was equipped with a circular cap at the top to prevent mice from ascending and was secured to a base. Before formal testing, mice completed 3–5 unrestricted training trials. For each test trial, a mouse was placed near the top of the pole facing upward. During this acclimation period, bedding from the home cage was rubbed along the pole and placed at its base to provide a familiar olfactory cue and encourage downward movement. The latency to turn downward and the time required to descend the pole were recorded separately using a stopwatch. A maximum of 90 seconds was allowed to complete both actions. Mice that failed to turn, or that turned but failed to descend appropriately, fell or slid down the pole without catching themselves near the bottom, were given a time of 90 seconds for the test. Baseline performance was recorded for all five mice. Following drug administration, mice were tested at 20 minutes and subsequently at 10-minute intervals until the 60-minute time point. Xylazine doses of 3, 6, and 12 mg/kg were assessed.

### Fine Motor Skills

The adhesive removal test was used to assess fine motor skills by measuring the time required for mice to remove an adhesive sticker placed on either the nose or forepaw. Two additional cages were used as resting cages and were alternated between trials. Mice were placed in the testing cage with bedding removed and allowed to acclimate for 15 min. During testing, mice were transferred individually from a resting cage to the testing cage. An adhesive label was placed either on the nose or on a forepaw while the mouse was manually restrained. The mouse was then placed in the testing cage, and a stopwatch was started to record the time required to remove the adhesive. Nose and forepaw removal latencies were evaluated separately. A maximum latency of 90 seconds was imposed; mice that failed to remove the adhesive within this period were assigned a time of 90 seconds. Baseline performance was recorded for all five mice. Following drug administration, mice were tested at 20 minutes and subsequently at 10-minute intervals until the 60-minute time point following treatment with 3, 6 or 12 mg/kg xylazine.

### Spontaneous Locomotor Activity

An infrared (IR) sensor system was modified to fit above the caging and used to continuously monitor movement and behavior without interference [17]. Mice were monitored in their home cages for 30 minutes to establish baseline activity recorded as IR beam crossing / minute. Following baseline recording, xylazine was administered at 3, 6, or 12 mg/kg, and mice were monitored for an additional 90 minutes. A novel object consisting of food and a cotton square was introduced 60 minutes post-administration to promote exploratory movement.

### Physiological Monitoring

#### Arterial Saturation, heart and respiratory rate

The MouseOx^®^ Plus System (STARR Life sciences, Oakmont, PA) was used to noninvasively monitor arterial oxygen saturation, heart and breath rate in mice via pulse oximetry. A collar sensor was positioned around the back of the neck and behind the ears to collect physiological measurements. Mice were placed in circular acrylic enclosures (Pinnacle Technology, Lawrence KS) where they were allowed to move while tethered via a circular swivel to the monitoring system. Bedding was placed on the bottom of each enclosure. Baseline measurements were collected during a 10-minute period prior to xylazine administration of 3, 6, or 12 mg/kg. Measurements were collected continuously and recorded every second through 60 minutes following dosing. Data were analyzed using the MouseOx^®^ Plus software.

#### Peripheral O2

Peripheral O_2_ was collected using the PhysioSuite system (Kent Scientific, Torrington, CT) equipped with a paw clip sensor. Mice were anesthetized using isoflurane (1-2%) and medical air. A standard air mixture (80% N_2_ / 20% O_2_) was used in order to generate a translational model as most humans using xylazine mixed with other narcotics, are not typically breathing pure oxygen. The paw sensor was connected following the establishment of anesthesia. While under anesthesia, mice were warmed with a hot pad set at 39° C. Peripheral oxygen saturation was monitored for 30 min before treatment to establish baseline values. Mice then received saline, 3 mg/kg xylazine, or 6 mg/kg xylazine and were monitored for an additional 60 min. SpO_2_ measurements were recorded every second. Any dropoff from the equipment that resulted in a reading of 0 was excluded from the analysis.

#### Nociception

Tail Flick: A Tail Flick Analgesia Meter (Columbus Instruments) was used to assess nociceptive responses to a thermal tail stimulus. Mice were placed individually in restraining tubes with the tail positioned within the sensing groove of the apparatus. The radiant heat source was set to an instrument intensity of 6. Application of the thermal stimulus continued until the animal withdrew or flicked its tail, at which point the instrument automatically terminated the stimulus and recorded response latency. Baseline measurements were collected prior to drug administration. Escalating doses of xylazine were administered to characterize the dose-dependent effect of xylazine on nociceptive responses and generate an ED50 response curve. The cumulative xylazine dose range evaluated ranged from 0.5-40 mg/kg. Mice were tested then administered the next cumulative dose at 15-minute intervals. A 10-s maximum exposure time was used to minimize the risk of tissue injury.

Hot Plate: A Hot Plate Analgesia Meter (Columbus Instruments) was used to assess nociceptive responses to a 55°C heat stimulus. Before testing, mice were acclimated for 15 min on the inactive apparatus. Individual mice were placed on the heated surface, and latency to the first predefined nociceptive response (hind-paw flicking, hind-paw licking or guarding, jumping, vocalization, or use of the tail to cover the paws) was recorded. Following drug administration, mice were tested at 15-minute intervals followed by administration of the next dose. The xylazine dose range evaluated ranged from 0.5-40mg/kg. A maximum exposure latency of 30s was imposed to prevent thermal injury.

The Percentage of Maximum Potential Effect (%MPE) was calculated using the following formula:

%MPE = (Post-drug Exposure – Baseline) / (Maximum Exposure Time – Baseline) x 100

### Statistics

Statistical analyses were performed using GraphPad Prism 11 (GraphPad Software, Boston, MA, USA). Measurements collected over time were analyzed using a two-way ANOVA, with time and xylazine dose as factors. When appropriate, repeated measures were incorporated to account for serial measurements obtained from the same animals. Significant main effects and/or time × dose interactions were followed by Dunnett’s multiple-comparisons test to compare treatment groups with the 0-minute time point (Baseline) at individual time points. Repeated-measures analyses were corrected for non-sphericity using the Geisser–Greenhouse epsilon; degrees of freedom are reported accordingly. To evaluate the integrated response over the observation period, area under the curve (AUC) values were calculated for each animal and analyzed using one-way ANOVA followed by Tukey’s multiple-comparisons test for pairwise comparisons among doses. Data are presented as mean ± SEM unless otherwise indicated. Statistical significance was defined as P < 0.05.

## Results

### Xylazine impaired motor coordination and balance in a dose-dependent manner

The Rotarod test is used to measure motor coordination, equilibrium behavior, and balance. It consists of an elevated, horizontal, rotating bar that turns at increasing speeds. Typically used in PD research and stroke recovery research, it was employed herein to determine xylazine’s effects on the motor coordination [16, 18, 19].

Xylazine produced dose-dependent impairment in rotarod performance (Fig 1A). As the concentration of xylazine increased, the time spent on the Rotarod decreased. The performance of the mice dosed with 3 mg/kg of xylazine dropped at 20 minutes post-injection and plateaued for the following timepoints. The mice dosed with 6 mg/kg of xylazine had a steady decline in motor coordination up to the 40-minute mark, then began to recover their coordination at 50 minutes post-injection. The performance of the mice dosed with 12 mg/kg of xylazine declined over the course of the full 60-minute experiment, showing no signs of recovery in motor coordination by the end of the testing period. Analysis of the integrated response by AUC demonstrated significant differences among treatment groups, with the largest reduction observed following 12 mg/kg xylazine.

**Fig 1.**
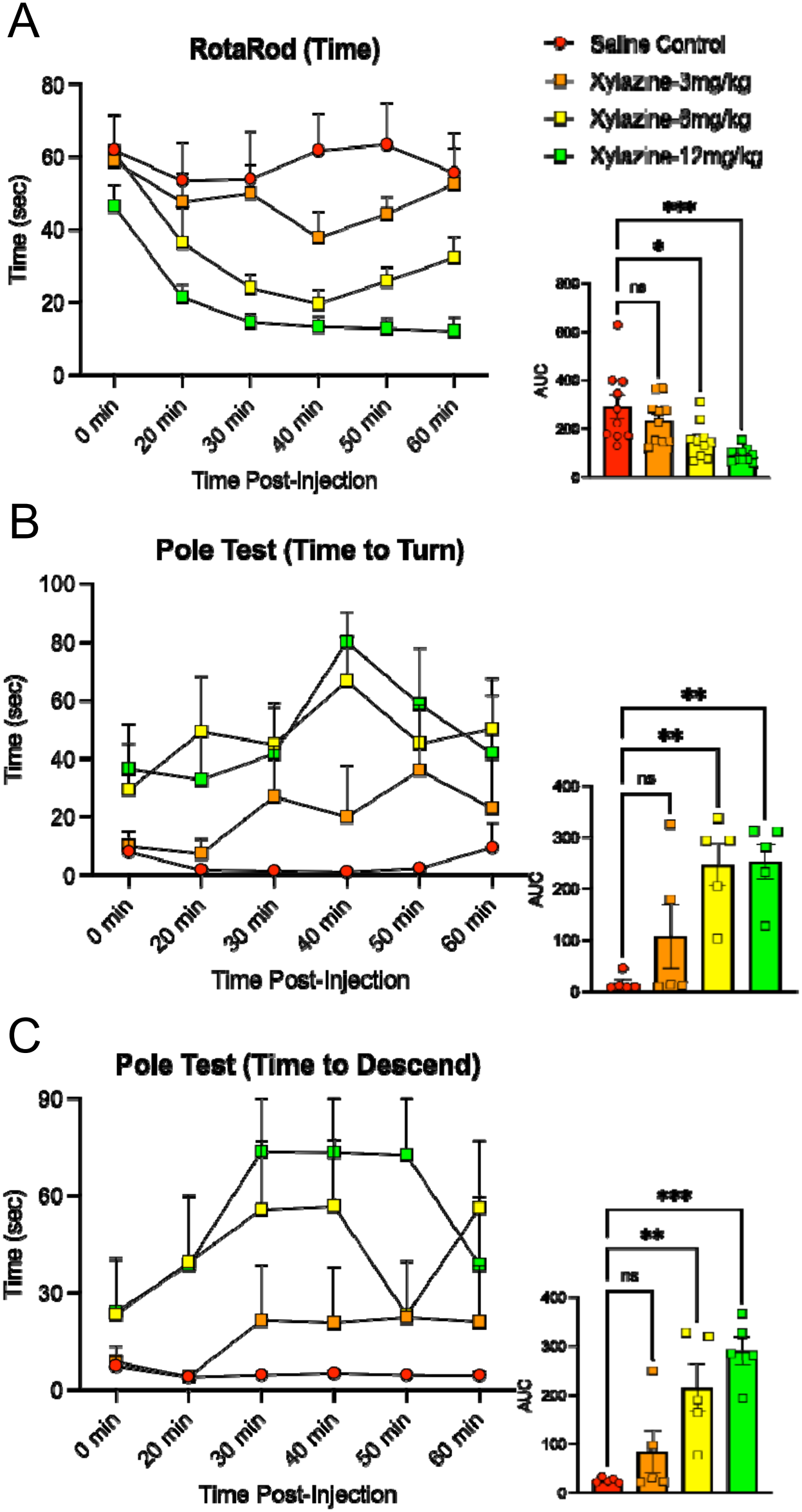
Motor coordination testing following escalating doses of xylazine. Balance and motor coordination were measured using the Rotarod (A) and the pole test (B, C) following a dose of either 3, 6, or 12mg/kg of xylazine. Increasing the dose of xylazine decreases the time (A) spent on the Rotarod, n=10 per group. Significant effects of dose (F(3, 36) = 7.343, P = 0.0006) and time (F(3.785, 136.3) = 12.69, P < 0.0001), as well as a significant dose × time interaction (F(11.36, 136.3) = 2.471, P = 0.0069). The effects of dose for the pole test for time to turn (B) were (F(3, 16) = 6.916, P = 0.0034) and time (F(3.887, 62.03) = 17.09, P < 0.1610), and dose × time interaction (F(11.36, 62.03) = 0.7814, P = 0.6635), were observed. The effects of dose for the pole test for time to descend (C) were (F(3, 16) = 98.94, P = 0.0006) and time (F(4.386, 70.18) = 16.17, P < 0.1746), and dose × time interaction (F(13.16, 70.18) = 0.7526, P = 0.7070), were observed. (A-C) The integrated response was quantified as AUC (right panel). AUC values were analyzed by one-way ANOVA (A) (F(3, 36) = 8.125, P = 0.0003), (B) (F(3, 16) = 7.494, P = 0.0024), (C) ANOVA (F(3, 16) = 11.57, P = 0.0003) followed by Tukey’s multiple-comparisons test. Statistical significance is indicated as * P < 0.05, ** P < 0.01, ***P < 0.001.

Pole tests have also been used in assessing locomotor function and coordination in PD models [15, 20, 21]. The pole test measures the ability of the mouse to turn on the pole and the time it takes to descend the pole. Pole test performance demonstrated a similar dose-dependent effect (Fig 1B, Fig 1C). Xylazine increased both the latency to turn and the time required to descend the pole.

The mice dosed with 3 mg/kg experienced some difficulty turning, but not with descending the pole. However, the mice dosed with 6 mg/kg of xylazine had increased difficulty with the balance and the coordination it took to turn and descend the pole. Similar to the Rotarod test, the 12 mg/kg mice had the most difficulty performing the test and took the majority of time to complete the test, with several mice unable to complete the test while under the influence of a higher dose of xylazine. AUC analysis confirmed significant dose-related increases in both turn and descent times. These results indicate that 3 mg/kg produced measurable effects, while 6 and 12 mg/kg produced progressively larger effects on the pole test measures.

### Xylazine impaired adhesive-removal use of fine motor skills

The adhesive removal test has been used to measure sensorimotor impairments in stroke models [13, 14]. This tests the ability of the mouse to use fine motor skills with the forepaws to remove an adhesive dot from their nose or paw. Xylazine also impaired performance in this motor skill assay (Fig 2). Following a dose of 3 mg/kg of xylazine, the removal time for both the nose and the paw removal increased over baseline times. Greater increases were observed following 6mg/kg, while mice receiving 12 mg/kg displayed the longest removal latencies, particularly during the early post-treatment period. The effect was most pronounced for the forepaw assay, where several animals in the 12 mg/kg group approached or reached the 90-s cutoff at the 20-min time point. AUC analysis showed a significant increase in cumulative adhesive-removal latency at the higher xylazine doses. These data indicate that xylazine produces dose-dependent impairment in sensorimotor performance, with the most pronounced deficits observed at 12 mg/kg.

**Fig 2.**
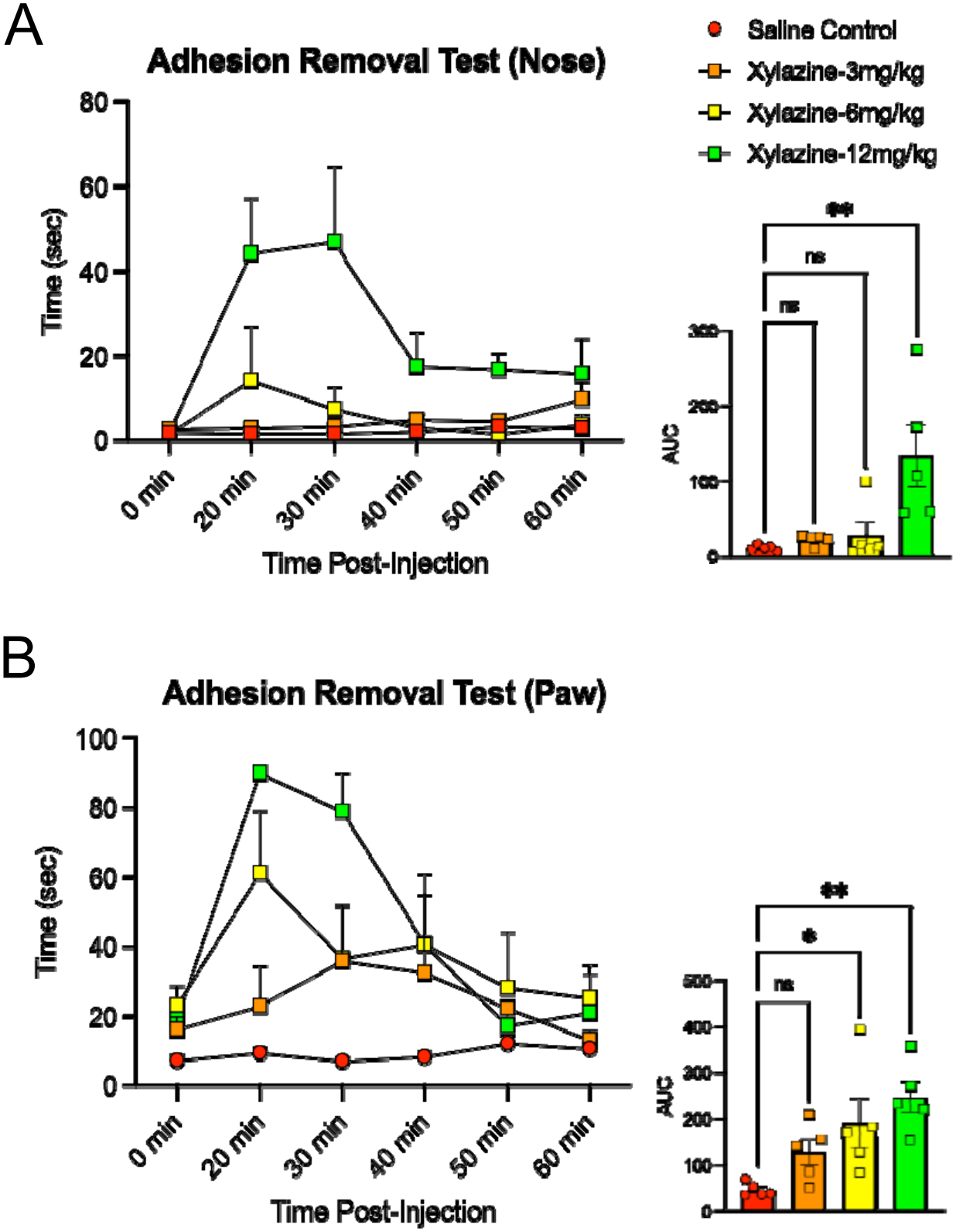
Fine motor skills assessment following increasing doses of xylazine. The adhesion removal test was used, timing the removal time from the nose (A) and the paw (B), following a dose of either 3, 6, or 12mg/kg of xylazine. n=5 per group. (A) Significant effects of dose (F(3, 16) = 6.075, P = 0.0058) and time (F(2.524, 40.38) = 4.924, P = 0.0077), as well as a significant dose × time interaction (F(7.572, 40.38) = 3.498, P = 0.0042), were observed. (B) Significant effects of dose (F(3, 16) = 6.026, P = 0.0060) and time (F(2.536, 40.57) = 8.698, P = 0.0003), as well as a significant dose × time interaction (F(7.607, 40.57) = 3.332, P = 0.0057), were observed. (A, B) The integrated response was quantified as AUC (right panel). AUC values were analyzed by one-way ANOVA (A) (F(3, 16) = 6.487, P = 0.0044), (B) (F(3, 16) = 6.238, P = 0.0052) followed by Tukey’s multiple-comparisons test. Statistical significance is indicated as * P < 0.05, ** P < 0.01

### Xylazine reduced spontaneous locomotor activity

An IR sensor positioned above the cage measured movement every minute. Spontaneous locomotor activity was reduced following xylazine administration (Fig 3). Activity declined rapidly following treatment in all xylazine groups relative to saline-treated controls. Following dosing, the mice were observed for an hour, then given a novel object to prompt exploratory behavior, then monitored for an additional 30 minutes. The mice dosed with 3 mg/kg of xylazine began moving following the addition of the novel object, returning to baseline levels by the end of the observation period. Animals receiving 6 mg/kg also demonstrated partial recovery at the addition of the novel object, but spontaneous movement remained below that observed for the 3 mg/kg group. Mice treated with 12 mg/kg had greatly reduced motion, and did not demonstrate a return to baseline levels during the observational period. AUC analysis demonstrated significant reductions in cumulative activity following xylazine administration.

**Fig 3.**
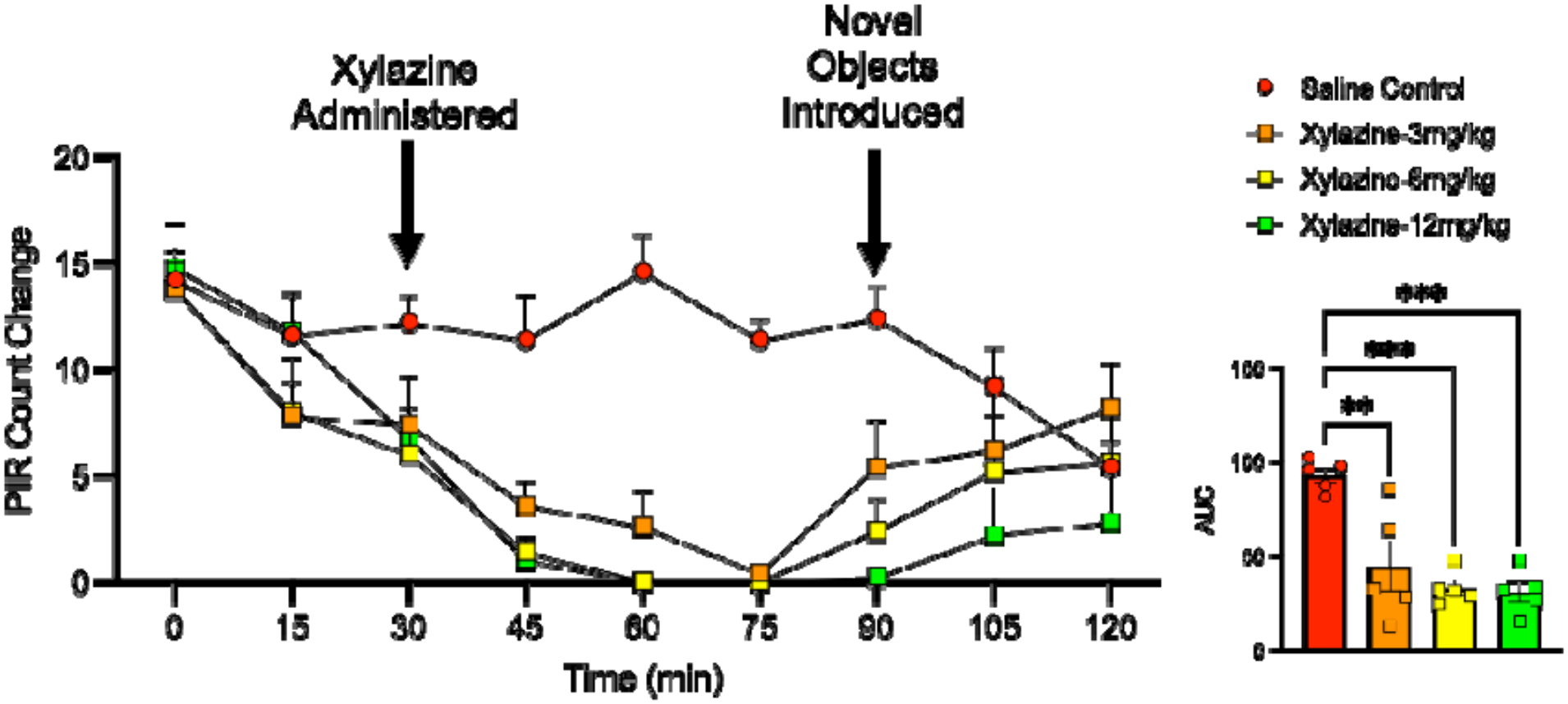
Assessing movement in mice following escalating doses of xylazine using the IR sensor. Spontaneous movement was assessed following the administration of either 3, 6, or 12 mg/kg of xylazine. n=5 per group. Significant effects of dose (F(3, 16) = 11.19, P = 0.0003) and time (F(5.340, 85.44) = 22.09, P < 0.0001), as well as a significant dose × time interaction (F(16.02, 85.44) = 3.621, P < 0.0001), were observed. The integrated response was quantified as AUC (right panel). AUC values were analyzed by one-way ANOVA (F(3,16) = 14.26, P < 0.0001) followed by Tukey’s multiple-comparisons test. Statistical significance is indicated as follows ** P < 0.01, ***P < 0.001.

### Xylazine reduced heart rate and respiratory rate

We monitored a range of vitals including arterial O_2_, heart rate, and breath rate using a flexible collar and tethered swivel arrangement, allowing continuous monitoring without anesthesia. Xylazine produced rapid and dose-dependent cardiovascular and respiratory effects (Fig 4A, B, C). Following dosing with xylazine, both heart rate and breath rate dropped within 10 minutes and remained depressed throughout the monitoring period. The magnitude of bradycardia increased with dose, with the 12 mg/kg group exhibiting the largest decrease. Significant differences among dose groups were noted and consistent with previous literature, where higher doses resulted in more prolonged physiological effects [22, 23].

**Fig 4.**
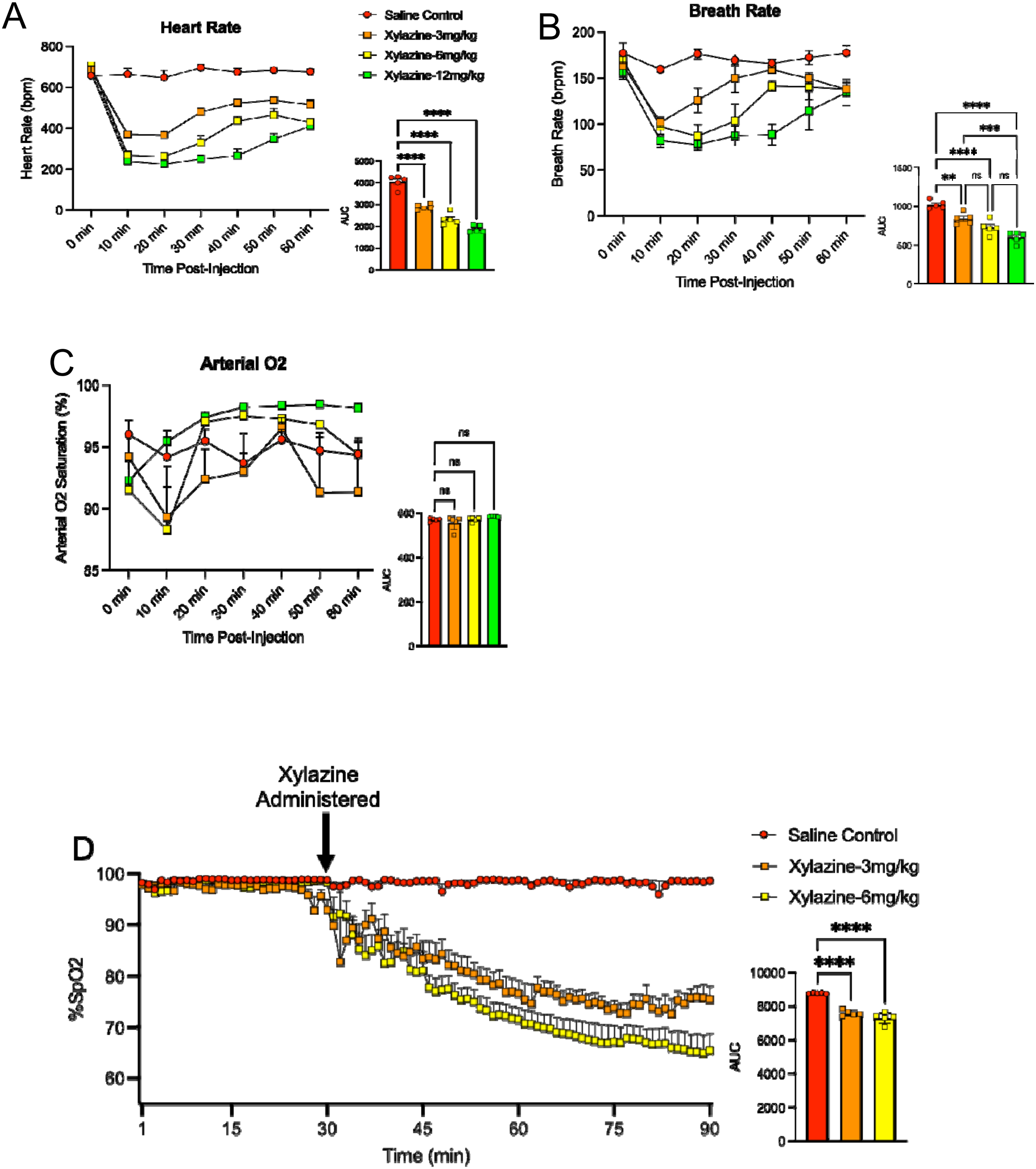
Dose– and time-dependent effects of xylazine vital signs following a dose of xylazine. The MouseOx Plus was used to measure heart rate (A), breath rate (B), and arterial O_2_ (C) following the administration of either 3, 6, or 12 mg/kg xylazine. (A) Significant effects of dose (F(3,16) = 79.32, P < 0.0001) and time (F(3.028, 48.44) = 121.9, P < 0.0001), as well as a significant dose × time interaction (F(9.083, 48.44) = 18.24, P < 0.0001), were observed. (B) Significant effects of dose (F(3,16) = 27.58, P < 0.0001) and time (F(3.468, 55.49) = 16.62, P < 0.0001), as well as a significant dose × time interaction (F(10.40, 55.49) = 2.988, P = 0.0040), were observed. (A-C) The integrated response was quantified as AUC (right panel). AUC values were analyzed by one-way ANOVA (A) (F(3, 16) = 89.47, P < 0.0001), (B) F(3, 16) = 30.28, P < 0.0001), (C) F(3, 16) = 2.162, P = 0.1324) followed by Tukey’s multiple-comparisons test. (D) Peripheral SpO_2_ was measured over time following administration of 3 or 6mg/kg xylazine at the time indicated by the black arrow (n = 5 mice per group). Significant effects of dose (*F*(2,1080) = 1637, *P* < 0.0001) and time (*F*(89,1080) = 41.11, P < 0.0001), as well as a significant dose × time interaction (*F*(178,1080) = 11.01, P < 0.0001), were observed. The integrated response was quantified as AUC (right panel). AUC values were analyzed by one-way ANOVA (*F*(2,12) = 67.00, P < 0.0001) followed by Tukey’s multiple-comparisons test. Statistical significance is indicated as ** P < 0.01, ***P < 0.001, ****P < 0.0001

In a separate experiment, we evaluated peripheral O_2_ in anesthetized mice using a paw sensor (Fig 4D). Once anesthetized, a 30-minute baseline was run to determine the normal SpO_2_ levels of the mice (between 97 and 99%). Peripheral SpO2 measured using the PhysioSuite system declined progressively following administration of 3 or 6 mg/kg xylazine to anesthetized mice. SpO_2_ of mice dosed with 3 mg/kg of xylazine dropped to around 75% by the end of the hour, whereas the levels of the 6 mg/kg mice dropped as low as 60%, the pre-determined cutoff value. Based on these results, an effective dose range in this assay would be 3-6 mg/kg.

### Xylazine produced dose-dependent antinociception

Xylazine increased nociceptive-response latency in both the tail-flick and hot-plate assays (Fig 5). Dose-response analysis demonstrated progressively increasing percentage maximum possible effect (%MPE) with increasing xylazine dose in both assays. The calculated ED50 for the tail-flick assay was 4.294 ± 0.3693 mg/kg, whereas the ED50 for the hot-plate assay was 7.212 ± 0.4455 mg/kg. These findings indicate that xylazine produced measurable antinociceptive effects in both spinally mediated tail-withdrawal and integrated hot-plate responses, with a lower ED50 observed in the tail-flick assay. Although the ED50s calculated in this experiment fall within the dose ranges used in the previous experiments, the nociception endpoints in this study cannot fully distinguish antinociception from sedation-related suppression, which may have occurred at these doses.

**Fig 5.**
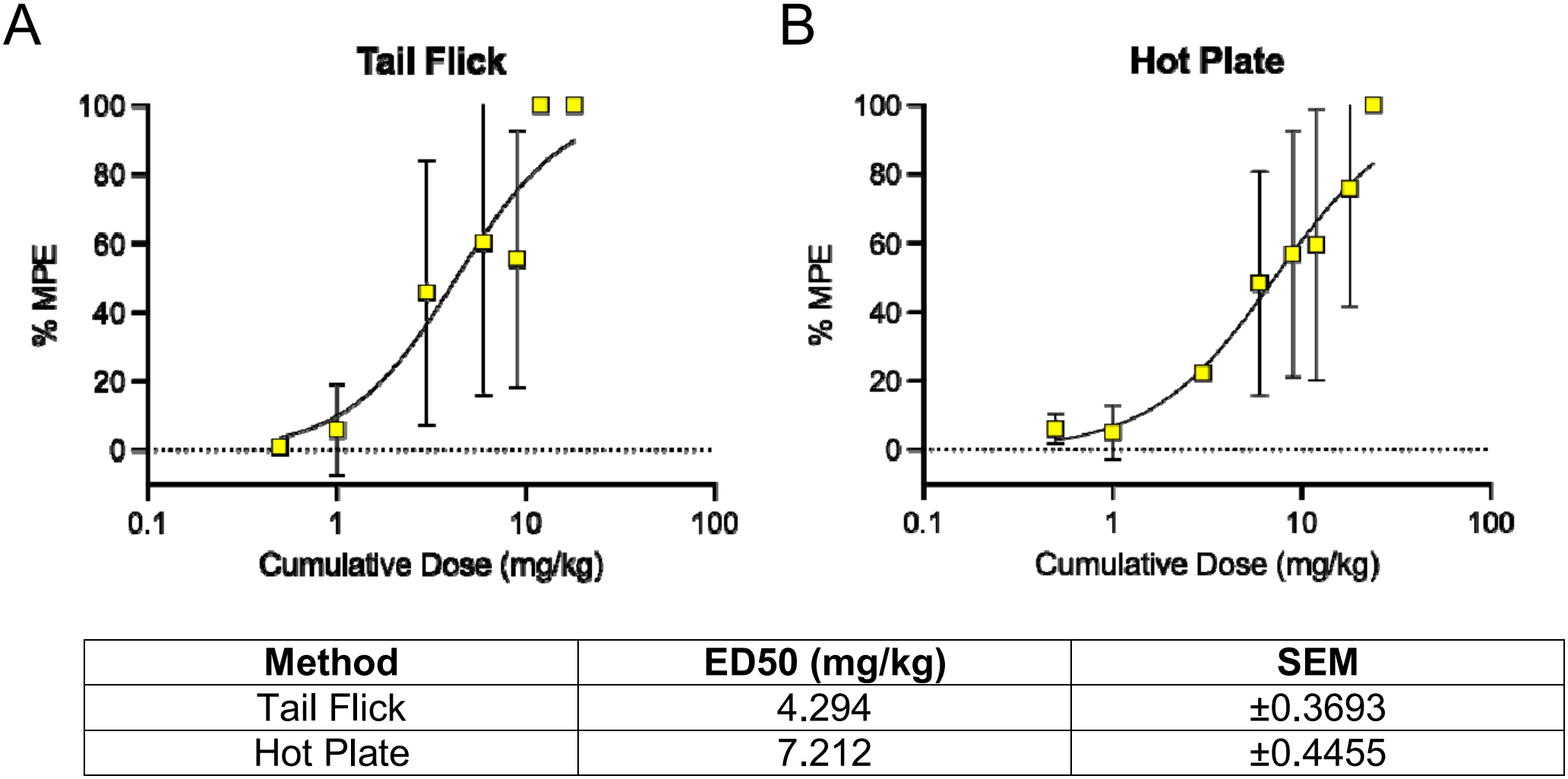
Nociception response to xylazine and calculated ED50. The tail flick and hot plate were used to find the analgesic ED50 of xylazine. n=5 per group. Curves were determined using a non-linear regression curve fit where X is the concentration, and the Bottom constant = 0 and the Top constant = 100.

### Reversing the effects of xylazine

We utilized the MouseOx^®^ Plus system to monitor arterial O_2_, heart rate, and respiratory rate during the xylazine reversal process. Following a 12 mg/kg dose of xylazine the heart and breath rate both dropped significantly after 10 minutes. Following a dose of atipamezole, both the heart and respiratory rates began to increase, and both were at or near baseline levels 20 minutes post administration (Fig 6A, B, C). In contrast, in mice dosed with naloxone, the heart and respiratory rates remained depressed throughout the monitoring period, and showed no signs of improvement. A combination of both naloxone and atipamezole also reversed the effects of xylazine, however, it mimicked the atipamezole only, indicating that naloxone has no effect on xylazine induced changes in arterial O_2_, heart rate, and respiratory rate. Based on these results, following a large dose of xylazine, atipamezole can be used to reverse the effects depressive effects it has on the vitals of mice.

**Fig 6.**
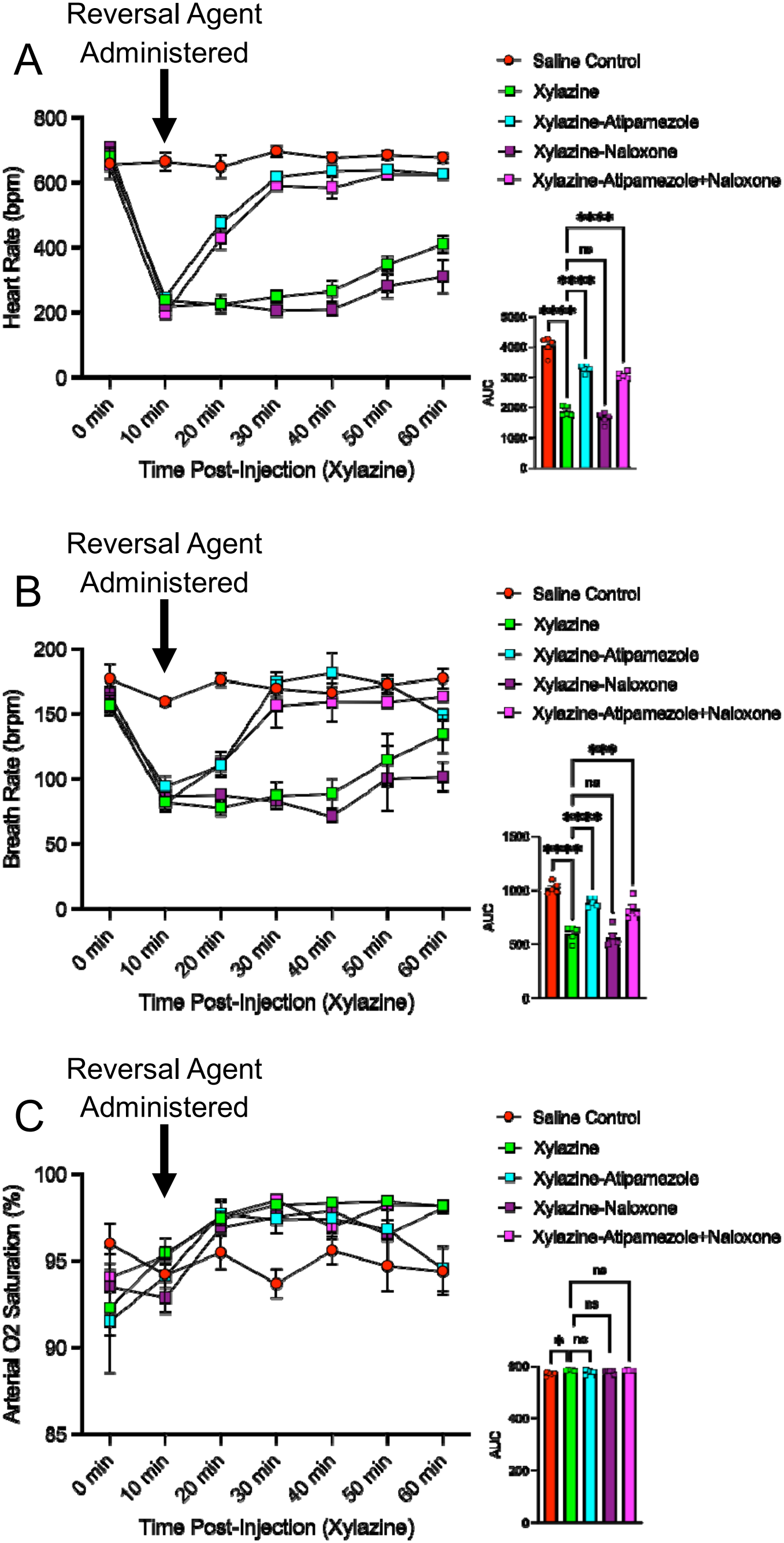
Atipamezole reverses the effects of xylazine. The MouseOx^®^ Plus was used to measure heart rate (A), breath rate (B), and arterial O_2_ (C) following a dose of 12 mg/kg xylazine followed by the administration of atipamezole, naloxone, or a mixture of the two agents. (A) Significant effects of dose (F(4,20) = 122.0, P < 0.0001) and time (F(2.886, 57.73) = 163.1, P < 0.0001), as well as a significant dose × time interaction (F(11.55, 57.73) = 29.99, P < 0.0001), were observed. (B) Significant effects of dose (F(4,20) = 38.05, P < 0.0001) and time (F(3.737, 74.75) = 24.87, P < 0.0001), as well as a significant dose × time interaction (F(14.95, 74.75) = 5.547, P < 0.0001), were observed. (A-C) The integrated response was quantified as AUC (right panel). AUC values were analyzed by one-way ANOVA (A) (F(4, 20) = 147.4, P < 0.0001), (B) F(4, 20) = 38.65, P < 0.0001), (C) F(4, 20) = 4.567, P = 0.0088) followed by Tukey’s multiple-comparisons test.

## Discussion

Xylazine is an α2-adrenergic receptor agonist that has documented physiological effects, including sedation, bradycardia, hypotension, and reduced motor activity [1, 22, 24]. The present study demonstrates that the sedative xylazine produces measurable, dose-dependent impairment across multiple behavioral and physiological measurements in mice. Increasing doses of xylazine reduced motor coordination, balance, sensorimotor performance, and spontaneous locomotor activity while also producing marked decreases in heart rate, respiratory rate, and peripheral oxygen saturation. Additionally, xylazine was found to have antinociceptive properties as measured by tail-flick and hot plate responses. Taken together, these findings demonstrate that xylazine impairment is multidimensional and can be effectively quantified using behavioral, cardiorespiratory, and nociceptive endpoints.

The behavioral consequences of α2-adrenergic receptor activation are particularly relevant to the interpretation of physiological impairment in animal models. The α2 receptors are distributed throughout brain regions involved in motor control, cardiovascular regulation, and analgesia [25]. In the present study, rotarod and pole-test performance progressively declined with increasing xylazine dose. These findings indicate that xylazine substantially disrupts coordinated motor performance and balance. Therefore, xylazine-induced behavioral impairment is likely to reflect a combination of altered motor coordination, balance, fine motor skills, decreased muscle tone, and cardiovascular effects rather than a single neurological deficit [6, 7]. This distinction is important when interpreting behavioral tests as a reduction in performance may represent direct effects on motor circuitry, generalized CNS depression, or a combination of physiological effects.

The use of established behavioral assays commonly used in neurological disease models provided a useful framework for separating these potential effects. The use of assays developed for PD and stroke paradigms, therefore, provided a multidimensional approach for characterizing xylazine-induced impairment through the use of established disease models, which provided the framework for the quantification of xylazine’s physiological effects. Previous work in PD mice demonstrated that some models exhibit subtle deficits that are not detected by a single test alone, which emphasized the value of using several tests rather than relying on a single test to measure behavior [15, 20]. Similarly, stroke studies also demonstrated that utilizing different tests captured distinct aspects of post-injury sensorimotor dysfunction [26, 27]. Therefore, rather than relying on a single behavioral test, we combined tests that measure different components of physiologic behavior to help determine whether xylazine affects locomotor activity, motor coordination, balance, movement initiation, or fine motor control. Rotarod and pole testing capture overlapping but distinct components of motor performance, including balance, coordination, strength, movement initiation, and endurance [15, 16]. The adhesive-removal test provided an additional measure of sensorimotor function requiring tactile detection, movement initiation, and coordinated forepaw and head movements [13, 14]. The dose-dependent increase in adhesive-removal latency observed here therefore complements the rotarod and pole-test findings and supports the conclusion that xylazine impairment extends beyond generalized reductions in spontaneous movement. It is important to note that the use of these models in this study does not suggest that xylazine reproduces the underlying pathology of either disease; but rather, the behavioral assays developed for these models provided sensitive and reproducible measures of nervous-system function that can be applied to pharmacological impairment.

Spontaneous locomotor activity provided a further measure of xylazine-induced CNS depression. Activity decreased rapidly following xylazine administration and recovered more slowly as dose increased. The incomplete recovery observed at the higher dose during the testing period is consistent with the more persistent impairment observed in the rotarod and pole tests, further demonstrating that xylazine-induced impairment extends beyond 60 minutes and the mice may not fully recover for multiple hours following a large dose of xylazine. The ability to quantify both spontaneous behavior and performance in structured motor tests may be particularly useful because these measures capture different aspects of drug-induced impairment.

The cardiorespiratory findings further demonstrate that behavioral impairment occurred in parallel with systemic physiological depression. Xylazine produced rapid reductions in heart rate and respiratory rate, with greater and more prolonged effects at higher doses. Because xylazine produces both central nervous system depression and systemic cardiovascular effects, the ability to monitor cardiovascular and respiratory variables is particularly relevant to xylazine as it produces bradycardia, hypotension, and can also contribute to respiratory depression. The use of the MouseOx^®^ Plus system in stroke and seizure models provided a precedent for integrating physiological and behavioral measurements [27, 28]. In mouse models of focal cerebral ischemia, investigators used the MouseOx^®^ Plus system to monitor heart rate, respiratory rate, and arterial oxygen saturation during experimental procedures, allowing the physiological status to be evaluated alongside behavioral experiments [27, 28]. We observed a decrease in heart rate, breath rate, and peripheral O_2_ following a dose of 3 mg/kg of xylazine and subsequent decreases in a dose-dependent manner following increasing doses of xylazine. These responses are consistent with the known cardiovascular effects of α2-adrenergic agonism, including reduced sympathetic outflow, bradycardia, and hypotension [7-9]. Naloxone did not alter any cardiorespiratory endpoint following xylazine, whereas atipamezole restored heart and respiratory rate to near baseline, indicating that the cardiorespiratory depression produced by xylazine in this model is mediated through α2-adrenergic receptors. Xylazine has been reported to act as a full agonist at the kappa-opioid receptor, although that work assessed antagonist-precipitated withdrawal rather than reversal of acute cardiorespiratory depression [10]. The naloxone dose used here is mu-preferring and any kappa-opioid contribution to the acute cardiorespiratory effects measured under the conditions reported herein is therefore minor relative to the α2-adrenergic component [8, 10, 29]. The MouseOx^®^ Plus measurements, along with those of SpO_2_, provide an important physiological complement to the behavioral assays by demonstrating that impaired motor performance occurs in the context of substantial autonomic depression rather than as an isolated motor effect.

The nociception experiments provide additional information regarding the physiological profile of xylazine. Xylazine increased response latency in both tail-flick and hot-plate assays, yielding ED50 values of 4.294 mg/kg and 7.212 mg/kg, respectively. These findings are consistent with the established analgesic properties of α2-adrenergic agonists and demonstrate measurable antinociceptive activity within the same general dose range that produced behavioral and physiological impairment [30-33].

We do note that some limitations should be considered with respect to these findings. First, the experiments used relatively small groups of female BALB/c mice aged less than 6 months. No attempt was made to address sex, strain or age differences with respect to xylazine impairment. Given a potential for sex-dependent differences in pharmacological and physiological responses, additional studies incorporating male animals are necessary to determine the extent to which these findings can be generalized across sexes. Second, the present study evaluated acute xylazine administration and therefore does not address the effects of controlled, repeated or chronic exposure to xylazine doses. Third, xylazine was examined primarily as a single agent, whereas human exposure frequently occurs in combination with fentanyl and other drugs. Drug interactions may substantially alter the magnitude or duration of behavioral and physiological impairment. Finally, some endpoints were measured under anesthesia, while others were obtained in freely moving animals, and these experimental conditions should be considered when comparing responses across assays.

Despite these limitations, the combination of behavioral and physiological measurements examined here provides a practical framework for quantifying xylazine-induced impairment across multiple physiological parameters. The overall integration of the measures of locomotion, coordination, sensorimotor function, cardiorespiratory physiology, and nociception provides a more complete characterization of the acute effects of xylazine in mice, rather than one test that relies on a single behavioral or physiological endpoint. This multidimensional approach was particularly appropriate for xylazine since it produces overlapping central and peripheral effects. Measures evaluated in this study may provide a useful pathway in future studies examining xylazine toxicity, fentanyl/xylazine interactions, dose-response relationships, and candidate interventions designed to mitigate xylazine-associated impairment.

## Acknowledgments

We would like to thank Wellcome Leap for their support during this study.

